# Interpretable pathway-informed deep learning decodes context-specific cancer dependencies

**DOI:** 10.64898/2026.11.27.769209

**Authors:** Chien-Hung Shih, Yanhao Tan, Kevin Quann, Sawa Ito, Reuben Kapur, Wei Du, Tzu-Chieh Ho, Yu-Chiao Chiu

## Abstract

Cancer vulnerabilities are highly context dependent, yet the biological mechanisms linking cellular states to gene essentiality remain incompletely understood. Here, we develop PathDep, an interpretable pathway-informed deep learning framework that predicts context-specific gene dependencies while uncovering the molecular programs that govern these vulnerabilities. The model integrates pathway activity profiles of cancer cells with pathway-based functional representations of knockout genes and leverages contrastive pretraining to learn biologically informative gene embeddings from independent CRISPR screening datasets. Across 1,021 cell lines and 2,458 selectively dependent genes, the framework consistently outperformed existing deep learning and machine learning approaches and generalized to independent CRISPR and RNA interference datasets. Importantly, model interpretation transformed accurate prediction into biological discovery by identifying pathways associated with context-specific genetic dependencies. We found that an epithelial state is associated with stronger *EGFR* dependency, whereas epithelial-to-mesenchymal transition represents a bypass mechanism associated with *EGFR* independence. In myeloid leukemia, the model identified p53 signaling as a prominent pathway associated with *MEN1* dependency, nominating *TP53* status as a candidate biomarker for menin inhibitor response. Furthermore, pathway attribution predicted proteasome inhibition as a potential strategy to enhance menin-targeted therapy, which we validated by showing greater anti-leukemic activity with combined revumenib and carfilzomib treatment than with either agent alone. Together, PathDep bridges predictive modeling and mechanistic interpretation to advance the discovery and therapeutic translation of context-specific cancer dependencies.

## Introduction

A critical objective of precision oncology is to identify context-specific genetic dependencies that can be exploited as therapeutic vulnerabilities in individual tumors^1^. To this end, the Cancer Dependency Map (DepMap), established by the Broad Institute^1,2^ and Wellcome Sanger Institute^3,4^, has systematically cataloged genome-wide genetic dependencies through CRISPR-Cas9 loss-of-function screens across approximately one thousand genetically diverse cancer cell and organoid models. Together with complementary large-scale functional genomic studies, these resources have demonstrated that genetic vulnerabilities are highly context dependent, varying substantially across cancer lineages, molecular subtypes, and genomic backgrounds^5,6^. Such context specificity presents a major challenge for translating dependency maps into clinically actionable therapeutic strategies, as the complex and nonlinear relationships between cellular states and gene essentiality remain difficult to resolve. These challenges underscore the need for advanced computational frameworks capable of accurately predicting context-specific genetic dependencies while uncovering the biological mechanisms that govern them.

The comprehensive functional genomic resources generated by DepMap have catalyzed the development of computational frameworks for predicting gene dependencies in both cancer cell lines (CCLs) and patient tumors. Beyond improving predictive accuracy, these data-driven approaches exemplify the growing role of New Approach Methodologies (NAMs), which integrate human-relevant biological data and computational modeling to generate mechanistic, experimentally testable hypotheses while reducing reliance on extensive empirical screening^7,8^. Previous efforts have proposed a deep learning model (DeepDEP) that leverages unsupervised pretraining on tumor genomic profiles followed by fine-tuning on cancer cell lines with matched genomic and dependency data to construct a clinically relevant pan-cancer dependency map^9^.

More recently, a machine learning framework based on elastic net regression projected cell-derived gene dependencies onto tumors from The Cancer Genome Atlas (TCGA), enabling the prediction of drug responses and clinical outcomes^10^. Despite these advancements, important challenges remain in deciphering the biological basis of context-dependent genetic dependencies. Existing predictive models primarily rely on baseline gene expression profiles, limiting their ability to capture coordinated pathway activities and higher-order cellular programs that govern gene essentiality. Moreover, most approaches provide limited mechanistic insights into how distinct cellular states and genomic backgrounds determine genetic dependencies across cancer lineages. Addressing these challenges requires interpretable computational frameworks that accurately predict context-specific gene dependencies while revealing their underlying biological mechanisms, a key attribute for advancing the broader application of computational NAMs.

To systematically decode the mechanisms underlying context-dependent genetic vulnerabilities, we developed PathDep, an interpretable pathway-informed deep learning framework for predicting gene dependencies across diverse CCLs. The framework incorporates two methodological advancements. First, it represents both CCLs and knockout (KO) genes using pathway-level features that capture high-level biological functions, providing a biologically interpretable feature space for prediction and mechanistic inference. Second, it employs contrastive pretraining on an independent functional genomics resource to learn transferable representations of KO genes from similarities in their dependency profiles, thereby incorporating complementary functional knowledge into the predictive framework before fine-tuning for context-specific gene dependency prediction. The resulting framework achieves robust predictive performance and generalizes across independent functional genomics datasets. Beyond prediction, feature attribution analysis enables the identification of the pathway programs governing pan-cancer and lineage-specific genetic vulnerabilities. These mechanistic insights further inform experimentally testable therapeutic hypotheses, demonstrating the potential of the framework to accelerate the discovery of context-specific cancer vulnerabilities and guide precision oncology. Collectively, our study establishes PathDep as an interpretable computational framework that bridges predictive modeling with biological interpretation and illustrates the potential of computational NAMs to advance human-relevant cancer research.

## Results

### Cancer lineage specificity of selective gene dependencies

To systematically investigate the landscape of cancer cell vulnerabilities, we analyzed gene dependency profiles from the Broad Institute DepMap (version 2023Q4) across 1,021 cell lines, comprising 1,014 cancer cell lines representing 27 distinct cancer lineages and seven immortalized cell lines. We focused on 2,458 selectively dependent genes exhibiting variable dependency patterns (SD of gene effect scores across cell lines ≥ 0.2), representing 13.3% of the 18,443 genes screened (Fig. 1A). We next identified lineage-specific dependencies by testing whether strongly dependent cell lines (gene effect score ≤ -0.5) were significantly enriched within each cancer lineage relative to all other lineages (one-tailed Fisher’s exact test, *P* < 0.05). The number and distribution of these dependencies varied substantially across cancer lineages, with hematological lineages exhibiting the greatest number of lineage-specific dependencies (694 unique genes; Fig. 1B). The number of lineage-specific dependencies was positively correlated with the number of cell lines per lineage (Pearson correlation *r* = 0.64, *P* = 3.0 × 10^-4^; Supplementary Fig. S1). Notably, lymphoid and myeloid lineages exhibited substantially more lineage-specific dependencies than expected by the overall trend, whereas lung cancer exhibited markedly fewer.

**Figure 1.**
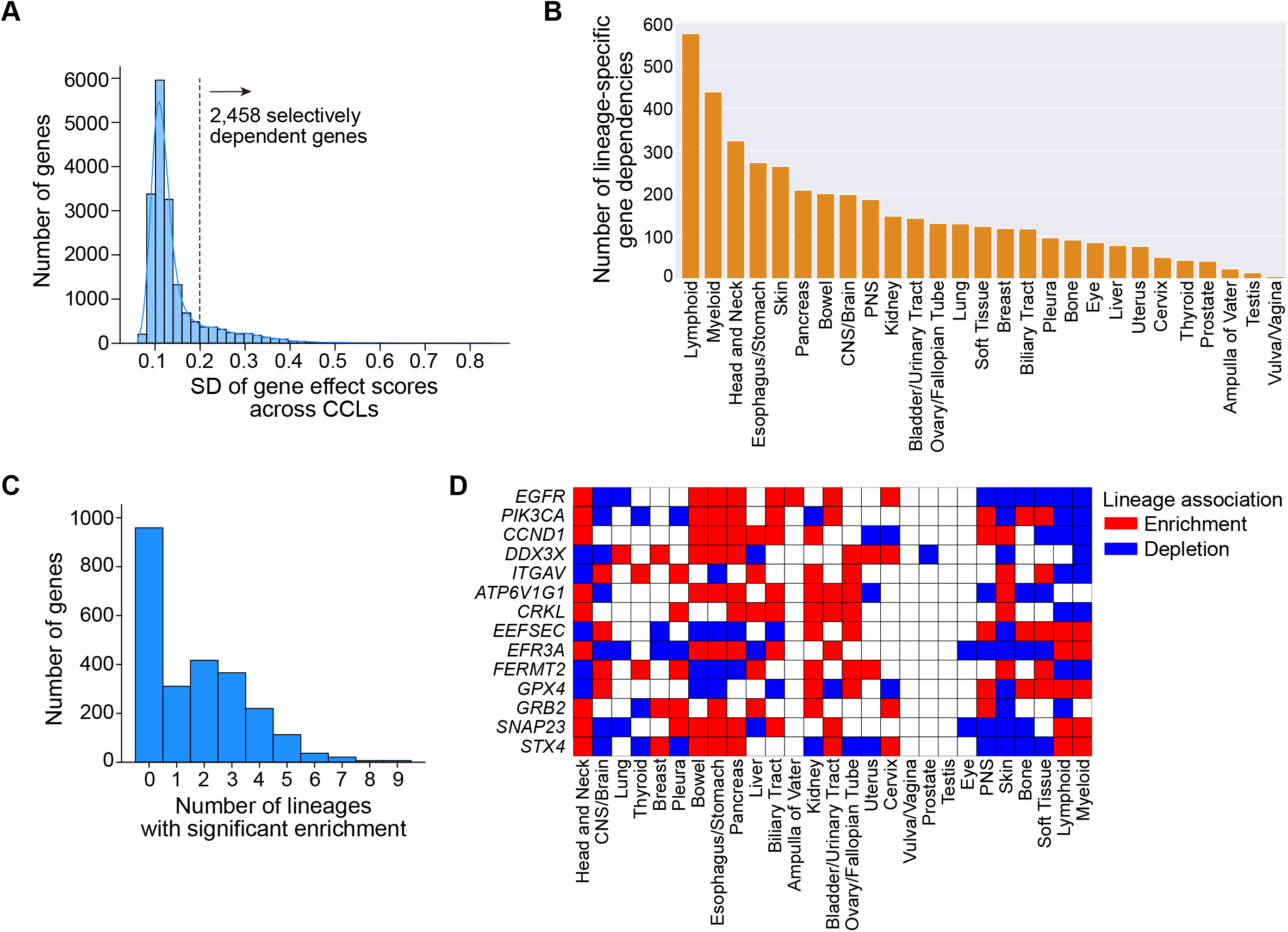
Landscape of context-dependent genetic dependencies derived from genome-wide CRISPR screens. **(A)** Distribution of the standard deviation (SD) of gene effect scores across cancer cell lines (CCLs) for individual gene knockouts in the Broad DepMap dataset. The dashed line indicates the selection threshold (SD ≥ 0.2), identifying 2,458 selectively dependent genes with variable dependency across CCLs that were selected for model construction. **(B)** Number of lineage-specific gene dependencies identified across 27 cancer lineages. For each gene, strongly dependent CCLs (gene effect score ≤ −0.5) were tested for enrichment within each lineage relative to all other CCLs using a one-tailed Fisher’s exact test (*P* < 0.05). **(C)** Distribution of the 2,458 selectively dependent genes according to the number of cancer lineages showing significant dependency enrichment. Genes at zero showed no significant lineage-specific enrichment. **(D)** Lineage association patterns of all genes exhibiting significant dependency enrichment across eight or nine cancer lineages identified in (C). Red indicates significant enrichment and blue indicates significant depletion of strongly dependent CCLs within each lineage; white indicates no significant association.

We next examined how broadly these dependencies were distributed across cancer lineages. A large fraction of the evaluated genes (1,687 of 2,458 genes, 69%) exhibited significant enrichment in only a limited number of lineages (≤ 2 lineages; Fig. 1C). Conversely, dependencies shared across many cancer lineages were uncommon, with only 14 genes (0.6%) exhibiting significant enrichment across eight to nine lineages. These broadly shared dependencies included several well-established cancer-associated genes annotated in the COSMIC database^11^, including *EGFR*, *PIK3CA*, *CCND1*, *DDX3X*, and *ITGAV* (Fig. 1D). Collectively, these findings demonstrate substantial heterogeneity in gene dependency across cancer lineages, providing a rationale for modeling the molecular features associated with gene dependency across distinct cellular contexts.

### PathDep: pathway-informed modeling of gene dependency with contrastive pretraining

Given the substantial heterogeneity of gene dependencies across cancer lineages, we sought to develop a predictive framework that could capture the molecular features associated with context-specific vulnerabilities. To enable downstream biological interpretation, we developed PathDep, a pathway-informed deep learning framework that integrates cellular pathway activity with functional representations of KO genes to predict gene dependency across diverse cellular contexts (Fig. 2). PathDep leverages two complementary CRISPR screening datasets: the Sanger dataset for contrastive pretraining of gene functional relationships and the Broad dataset for training and evaluating context-specific gene dependency prediction.

**Figure 2.**
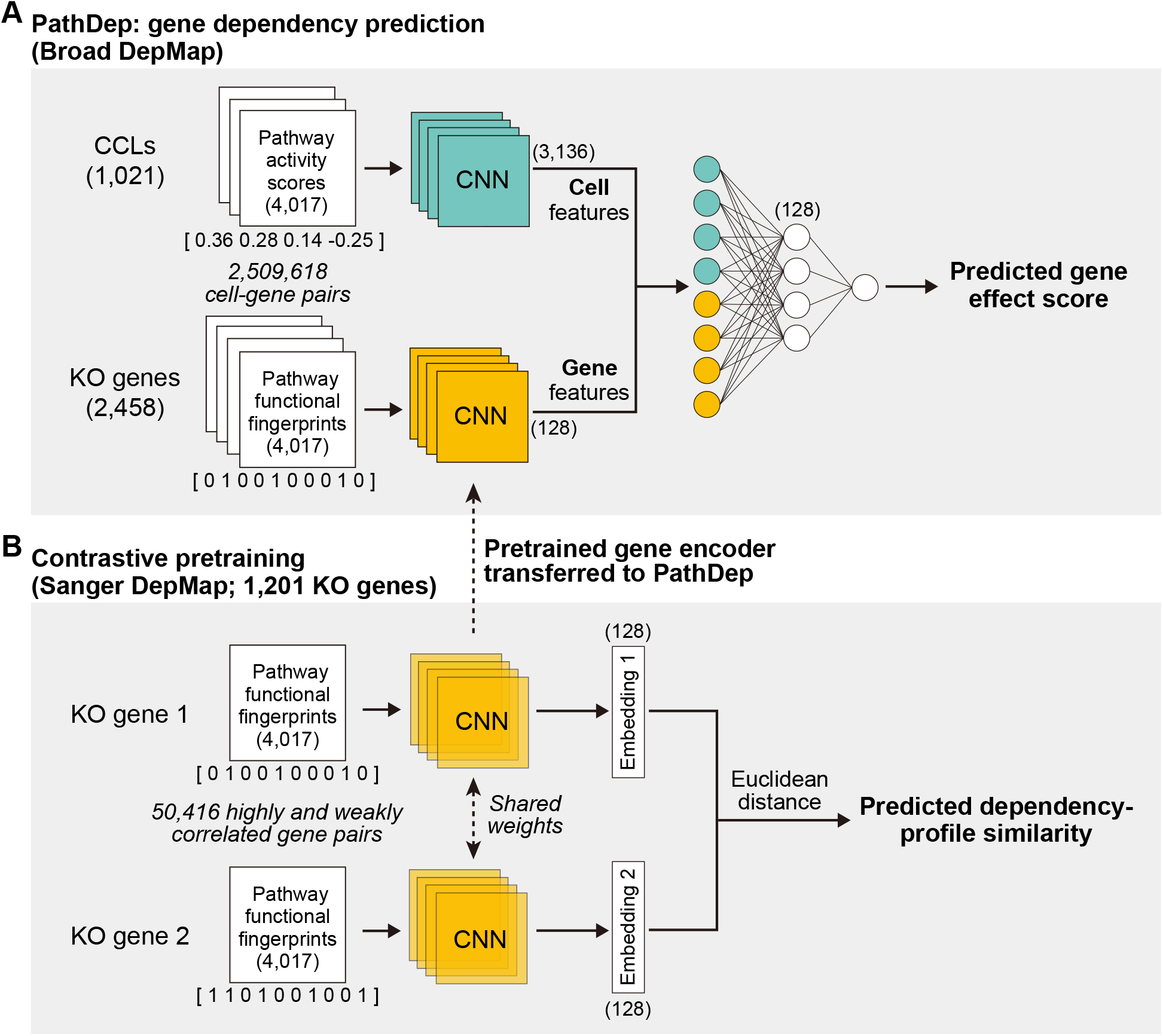
Architecture of PathDep, a pathway-informed deep learning framework with contrastive pretraining for predicting cancer gene dependencies. (A) Schematic of PathDep. The dual-input convolutional neural network (CNN) integrates pathway activity scores of 1,021 CCLs with pathway-based functional fingerprints for 2,458 knockout (KO) genes. The cell and gene branches independently encode their respective pathway features, and the resulting representations are integrated to predict the gene effect score for each cell-gene pair. Gene effect scores for model training were obtained from the Broad DepMap dataset. (B) Contrastive pretraining of the gene encoder using 1,201 KO genes from an independent Sanger CRISPR screen. Gene pairs with highly or weakly correlated dependency profiles were used to train a Siamese CNN that maps the pathway-based functional fingerprint of each gene to a 128-dimensional embedding. Contrastive learning optimizes the Euclidean distance between paired gene embeddings according to the similarity of their dependency profiles, defined by Pearson correlation across CCLs. The pretrained gene encoder architecture and parameters were subsequently transferred to the KO gene branch of the primary dependency prediction model.

Building on our previous DeepDEP framework for jointly modeling cellular molecular features and gene-level representations to predict cancer dependencies^9^, we designed PathDep to learn how the molecular state of a cell interacts with the functional representation of a KO gene to predict context-specific dependency (Fig. 2A). Each cell line was represented by activity scores across 4,017 pathway and functional gene-set features, whereas each KO gene was represented by a binary functional fingerprint indicating its membership in the same 4,017 gene sets. This shared feature space enabled the paired cell and gene features to be processed in parallel using a dual-branch convolutional neural network (CNN), in which the two subnetworks were trained using distinct architectures to learn their respective latent representations. The resulting cell and gene representations were integrated through a fully connected neural network to predict the gene effect score for each cell line-gene pair.

To further inform the functional representation of KO genes, we reasoned that genes with similar dependency patterns across cellular contexts are likely to share related biological functions. We therefore performed contrastive pretraining using the independent Sanger dependency dataset (Fig. 2B). We selected 3,369 of 17,458 screened genes with variable dependency profiles (SD ≥ 0.15) across 69 Sanger-screened cell lines not included in the Broad dataset, comprising 67 cancer cell lines and two immortalized cell lines spanning 15 cancer lineages. Pairwise correlations of gene dependency profiles were used to define functionally similar and dissimilar gene pairs, yielding 25,208 highly correlated pairs and a size-matched set of weakly correlated pairs (50,416 labeled pairs involving 1,201 genes; Fig. 2B). Using KO-gene functional fingerprints as input, the contrastive learning model, which is a dual-branch Siamese CNN sharing identical architectures and weights to learn the latent gene representations, was trained to capture these dependency-based functional relationships between genes. The pretrained architecture and parameters were subsequently transferred to the gene branch of PathDep.

PathDep was then trained and evaluated using the Broad DepMap dependency dataset. Pairing the 1,021 cell lines with 2,458 genes exhibiting selective dependency profiles yielded 2,509,618 cell line-gene pairs for model development (Fig. 2A). Following transfer of the pretrained gene branch, the entire network was fine-tuned for context-specific gene dependency prediction. To evaluate generalizability to previously unseen cellular contexts, the 1,021 cell lines were partitioned at the cell-line level into training (80%; *n* = 817), validation (10%; *n* = 102), and testing (10%; *n* = 102) sets. Model training and evaluation were repeated across 30 independent random partitions to assess robustness.

### Predictive performance and cross-platform validation

The contrastive pretraining model converged rapidly on the Sanger dataset, reaching a validation accuracy of 0.99 within 8 epochs for distinguishing gene pairs with similar versus dissimilar dependency profiles (Fig. 3A). This performance supports the model’s ability to learn dependency-informed functional relationships between genes. We next evaluated PathDep, following contrastive pretraining and fine-tuning on the Broad DepMap data, by calculating the Pearson correlation (*r*) between predicted and observed dependency profiles for each KO gene across 102 held-out cell lines (per-gene *r*) and averaging these correlations across all 2,458 genes. Pathway-level cellular features improved prediction compared with gene expression features (median average per-gene *r* across 30 partitions = 0.22 versus 0.20; paired one-tailed Student’s *t*-test, *P* = 1.3 × 10^-7^; Fig. 3B). Contrastive pretraining further improved performance over the same model without pretraining (0.23 versus 0.22; *P* = 9.7 × 10^-4^) and over the pretrained model using gene expression rather than pathway-level cellular features (0.23 versus 0.22; *P* = 4.3 × 10^-3^; Fig. 3B). Predictive performance increased for genes with greater variation in dependency across cell lines, reaching an average per-gene *r* of approximately 0.30 among the 218 genes with SD ≥ 0.4 (Supplementary Fig. S2). Evaluation from the cell-line perspective yielded substantially higher correlations overall, consistent with our previous observations^9^, and showed similar improvements across model designs (Fig. 3B). Across all held-out cell line-gene pairs, predicted and observed dependency scores were strongly correlated (*r* = 0.90 and *P* ∼ 0; Fig. 3C).

**Figure 3.**
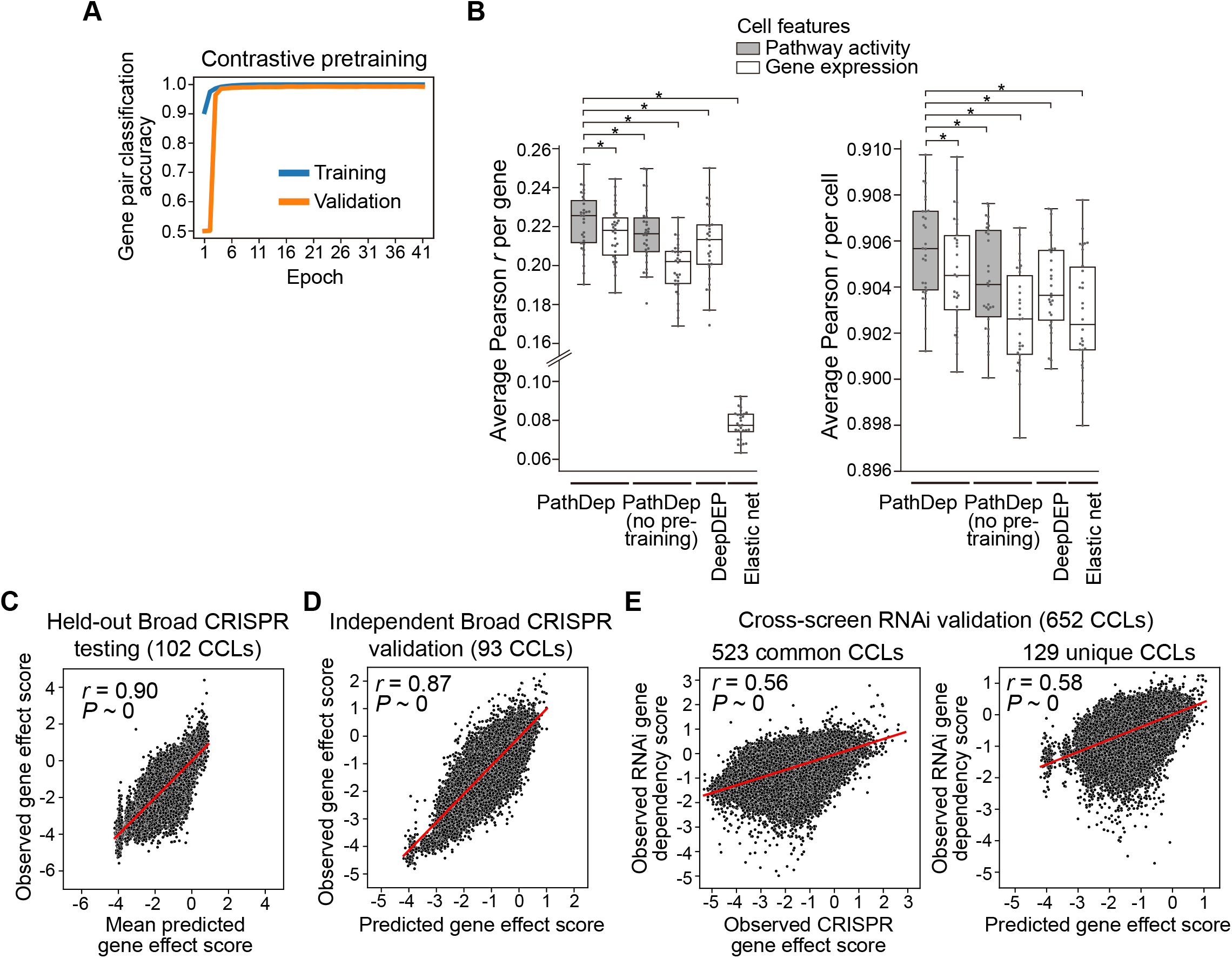
Performance evaluation and independent validation of PathDep. **(A)** Training and validation accuracy across epochs for the contrastive learning model trained to distinguish gene pairs with similar versus dissimilar dependency profiles in the Sanger dataset. **(B)** Performance comparison of PathDep with or without contrastive pretraining, DeepDEP, and elastic net regression in the Broad dataset. Models were trained using either pathway features (gray boxes) or gene expression profiles (white boxes) as cell features. Predictive performance was evaluated using the average Pearson correlation coefficient (*r*) per gene and per cell for 102 held-out CCLs (10% of all Broad CCLs). Box plots show the distribution of correlation coefficients across 30 independent random data partitions. Statistical significance between PathDep and the other models was determined using a paired one-tailed Student’s *t*-test (*, *P* < 0.05). **(C)** Overall predictive accuracy of PathDep in the held-out Broad testing dataset (102 CCLs × 2,458 genes). The scatter plot shows the relationship between original gene effect scores and mean predicted scores in the testing sets across 30 independent data partitions. **(D)** Independent validation of PathDep against empirical gene effect scores derived from 93 newly assayed CCLs in the Broad CRISPR screen (2025Q3) that were not available during model construction. **(E)** Cross-screen validation using an independent RNAi-based screen. As a reference for concordance between the two screening platforms, empirical Broad CRISPR and RNAi gene dependency scores were compared across 523 CCLs common to both datasets. Model-predicted gene effect scores were then compared with empirical RNAi gene dependency scores in 129 CCLs unique to the RNAi dataset.

We further benchmarked the final model against DeepDEP^9^ and elastic net regression^10^, which we re-implemented using the published architectures and hyperparameters. Our framework achieved higher average per-gene correlations than DeepDEP (median *r* = 0.21, *P* = 2.9 × 10^-4^) and elastic net (*r* = 0.08, *P* = 2.7 × 10^-32^), with consistent performance advantages observed using the per-cell metric (Fig. 3B).

We further evaluated model generalizability using two independent dependency datasets. For 93 cell lines newly profiled in the 2025Q3 Broad CRISPR dataset, predicted and observed dependency scores were strongly correlated across 2,450 genes (*r* = 0.87 and *P* ∼ 0; Fig. 3D). We next evaluated cross-platform generalization using genome-wide RNAi dependency screens^12^. As a reference for differences between screening modalities, dependency scores from Broad CRISPR and RNAi screens showed a correlation of *r* = 0.56 across 523 cell lines and 2,204 genes shared between the datasets (*P* ∼ 0; Fig. 3E, left). In 129 cell lines present exclusively in the RNAi dataset and therefore unseen during model development, model-predicted dependencies correlated with observed RNAi dependencies across 2,211 genes (*r* = 0.58 and *P* ∼ 0; Fig. 3E, right). Together, these results demonstrate that PathDep improves context-specific gene dependency prediction and generalizes to independent cell lines and an orthogonal gene-perturbation platform, supporting its subsequent use for model interpretation.

### Model interpretation reveals pathway determinants of context-specific gene dependency

Beyond predicting gene dependency, PathDep enables interrogation of the biological features contributing to individual predictions *in silico*. Because the model learns the relationship between cellular pathway activities and gene dependency resulting from a specific gene knockout, interpreting the trained model can reveal which pathway states contribute to stronger or weaker dependency in a given cellular context. We therefore applied sign-adjusted Integrated Gradients (IG) to quantify the directional influence of individual pathway features on each predicted cell line-KO gene dependency^13^ (see Methods). Although IG was calculated for both the cell-line and KO-gene branches, our subsequent biological interpretation focused on the cell-line branch to identify cellular pathways associated with dependency. Across 2.5 million cell line-KO gene combinations (1,021 cell lines × 2,458 KO genes), IG generated 4,017 pathway-level attribution values for each combination, providing a comprehensive map of pathway contributions to the predicted gene dependency across cellular contexts. For each cell line-KO gene prediction, the sign-adjusted IG score reflects the direction of the model’s response to increasing activity of a given pathway. Accordingly, negative scores indicate pathway activities that shift the prediction toward stronger dependency (a more negative gene effect score), whereas positive scores indicate pathway activities that shift the prediction toward weaker dependency. To ensure that model interpretation focused on correctly predicted dependency states, all subsequent IG analyses were restricted to cell line-KO gene pairs in which the observed and predicted gene effect scores agreed on dependency status (both ≤ -0.5 or both > -0.5; see Methods).

We first asked whether model interpretation could uncover biological organization underlying gene dependency that was not readily apparent from cellular pathway states or dependency measurements alone. To this end, we examined CCL-level IG profiles, representing pathway attributions averaged across all KO genes with concordant observed and predicted dependency status for each of the 1,021 CCLs (Fig. 4A). The IG profiles exhibited lineage-associated organization, with a clear separation between solid and hematological malignancies and clustering of several individual cancer lineages. To contextualize this observation, we compared the organization of IG profiles with that of baseline pathway activity and observed gene dependency profiles (Fig. 4A). Although pathway activity profiles exhibited a similar broad distinction between solid and hematological malignancies, observed gene dependency profiles showed considerably less apparent lineage-level organization. These observations suggest that model-derived pathway attributions retain lineage-associated biological information from cellular pathway states while capturing features relevant to gene dependency predictions.

**Figure 4.**
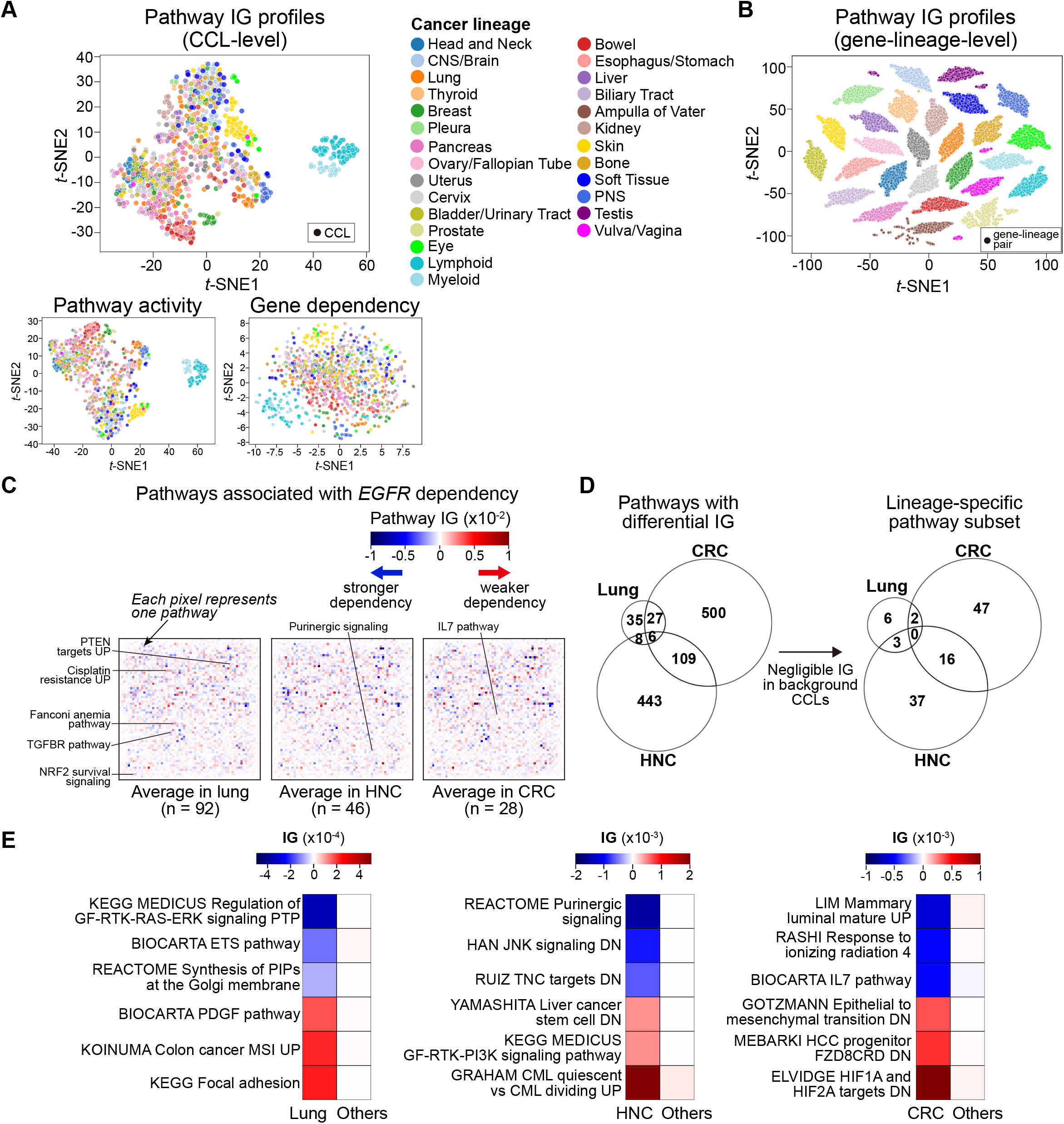
PathDep-derived pathway attributions using sign-adjusted Integrated Gradients (IG) reveal cancer lineage-specific mechanisms associated with gene dependencies. All IG-based analyses were restricted to cell line-KO gene pairs with concordant observed and predicted dependency status (both gene effect scores ≤ -0.5 or both > -0.5). (A) *t*-SNE projection of CCL-level pathway IG profiles (top), baseline pathway activity profiles (bottom left), and observed Broad gene dependency profiles (gene effect scores; bottom right) across 1,021 CCLs. For each CCL, the IG profile was calculated by averaging the sign-adjusted IG scores for each of the 4,017 biological pathways across all KO genes with concordant dependency status. Baseline pathway activity and observed gene dependency profiles comprised 4,017 pathways and 2,458 gene knockouts, respectively. Each dot represents an individual CCL. Colors denote the 27 cancer lineages indicated in the key. (B) *t*-SNE projection of gene-lineage-level pathway IG profiles across 4,017 biological pathways for 2,458 KO genes. Each dot represents a unique combination of a KO gene and a cancer lineage, with the corresponding IG profile calculated by averaging the sign-adjusted IG scores for each pathway across CCLs within the given cancer lineage with concordant dependency status for the specific KO gene. Colors denote cancer lineages as in (A). **(C)** Heatmaps showing lineage-level pathway IG profiles for *EGFR* dependency across 4,017 pathways in lung, head and neck (HNC), and colorectal (CRC) cancers. For each CCL-gene pair, PathDep generates an IG profile quantifying the directional contribution of each of the 4,017 pathways to the predicted dependency. Here, for *EGFR*, pathway IG values were averaged across CCLs with concordant *EGFR* dependency status within each cancer lineage to generate the corresponding lineage-level heatmap, with each pixel representing one pathway. Pathways discussed in the main text are labeled and indicated by arrows. Blue indicates negative sign-adjusted IG scores, for which increasing pathway activity is associated with stronger *EGFR* dependency (more negative predicted gene effect scores), whereas red indicates positive sign-adjusted IG scores associated with weaker *EGFR* dependency. **(D)** Venn diagrams showing the overlap of pathways associated with *EGFR* dependency across the three cancer lineages included in (C). The left panel shows differential pathways with non-negligible IG contributions and significantly different IG distributions between each target lineage and all remaining CCLs, with both groups restricted to CCLs with concordant *EGFR* dependency status. The right panel shows the lineage-specific subset of these differential pathways, defined by negligible IG in the background CCLs. **(E)** Representative top three pathways associated with stronger (blue) and weaker (red) *EGFR* dependency within the lineage-specific subsets for the three cancers.

We next examined whether this lineage-associated organization was more pronounced in the context of individual gene dependencies. Strikingly, when pathway IG profiles were examined for individual KO genes within each cancer lineage, they exhibited clear separation by cancer lineage (Fig. 4B). Notably, although cancer lineage labels were not used as model inputs or training targets, PathDep captured shared lineage-associated patterns of pathway attributions across distinct gene dependencies. Together, these findings highlight the ability of model interpretation to reveal lineage-associated biological organization in gene dependency predictions, providing a complementary perspective to cellular pathway states and observed dependency phenotypes. These findings laid the foundation for systematic IG-based interrogation of individual gene dependencies to identify cellular pathways associated with genetic vulnerabilities across cancer contexts.

### Lineage-specific pathway determinants of *EGFR* dependency

Among the 14 genes exhibiting significant dependency enrichment across the greatest number of cancer lineages, we selected *EGFR* as a proof of concept because of its well-established and therapeutically actionable role across multiple malignancies (Fig. 1D). We asked whether model interpretation could resolve distinct pathway contexts underlying *EGFR* dependency across cancer lineages. We focused on lung, colorectal, and head and neck cancers, in which *EGFR*-targeted therapies have demonstrated clinical relevance but variable therapeutic responses^14–16^. These cancers also exhibited contrasting lineage-level patterns of *EGFR* dependency in our initial analysis (Fig. 1D).

To identify lineage-specific pathway contributions to *EGFR* dependency, we performed differential IG analysis by comparing pathway IG values in cell lines from each target lineage with those from all remaining lineages, which identifies pathways with non-negligible predictive contributions that also differ significantly in magnitude between the two groups (see Methods). This analysis revealed highly distinct pathway landscapes associated with *EGFR* dependency across the three cancers (Fig. 4C and 4D, left panel; all pairwise Jaccard indices ≤ 0.1). In lung cancer, we identified 76 differential pathways (Fig. 4D, left panel). Prominent contributors included the Fanconi anemia pathway, *NRF2* survival signaling, the TGF-β receptor pathway, and cancer progression signatures, all of which were associated with stronger *EGFR* dependency, whereas cisplatin resistance signatures and *PTEN*-regulated targets were associated with weaker *EGFR* dependency (Fig. 4C and Supplementary Fig. S3A). Of note, among these 76 pathways, 11 showed negligible IG values specifically in non-lung cell lines, indicating lung-specific attribution (Fig. 4D, right panel; Methods). Within this subset, PTP-MAPK and ETS pathways were associated with stronger *EGFR* dependency, whereas focal adhesion signaling, microsatellite instability signatures, and the PDGF pathway showed opposing contributions (Fig. 4E). Colorectal and head and neck cancers similarly exhibited distinct lineage-specific attributions (Fig. 4D), including purinergic signaling associated with *EGFR* dependency in head and neck cancer and IL-7 signaling in colorectal cancer (Fig. 4C and E). Collectively, these findings indicate that model interpretation can resolve distinct pathway contexts associated with *EGFR* dependency across cancer lineages.

### Cross-lineage pathway determinants of *EGFR* dependency and independence

Having identified distinct lineage-specific pathway contexts associated with *EGFR* dependency, we next asked whether common biological programs distinguish *EGFR*-dependent from *EGFR*-independent cancer contexts across lineages. Our initial dependency analysis identified lineages enriched for strong *EGFR* dependency, including head and neck, bowel, stomach, and pancreatic cancers, as well as lineages depleted for strong *EGFR* dependency, including central and peripheral nervous system, bone, skin, and lymphoid/myeloid cancers (Fig. 1D). We therefore examined model-derived pathway IG profiles across CCLs with concordant observed and predicted *EGFR* dependency status. *t*-SNE visualization revealed clear separation between *EGFR*-dependent and -independent CCLs (Fig. 5A), suggesting distinct pathway contexts associated with their differential reliance on *EGFR*.

**Figure 5.**
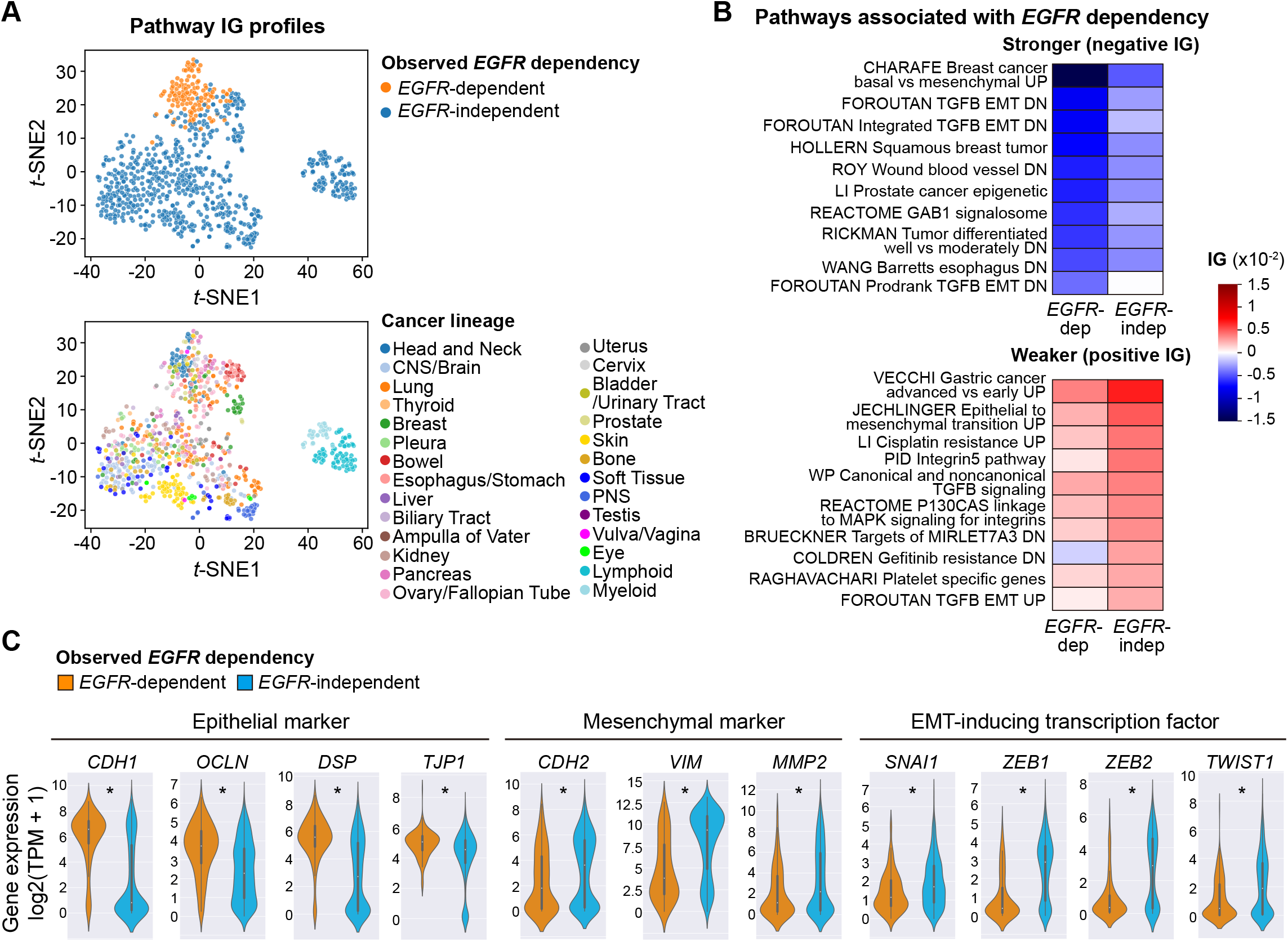
IG profiles reveal epithelial-mesenchymal transition states associated with *EGFR* dependency. **(A)** *t*-SNE projections of pathway IG profiles across 4,017 biological pathways for *EGFR* dependency in CCLs with concordant observed and predicted dependency status. The identical projection is colored by observed *EGFR* dependency status based on gene effect scores (top panel; *EGFR*-dependent defined as gene effect score ≤ -0.5) and by the 27 cancer lineages (bottom panel). **(B)** Heatmaps showing IG values of the top 10 pathways associated with stronger (negative IG; top) and weaker (positive IG; bottom) *EGFR* dependency, comparing *EGFR*-dependent (dep) and -independent (indep) CCLs with concordant observed and predicted dependency status. **(C)** Violin plots comparing the expression of EMT-associated genes between observed *EGFR*-dependent (orange) and -independent CCLs (blue), including epithelial markers, mesenchymal markers, and EMT-inducing transcription factors. Statistical significance was determined using a one-tailed Mann-Whitney U test (*, *P* < 0.05).

Across all cancer lineages, differential IG analysis of cell lines with concordant observed and predicted *EGFR* dependency status identified 1,218 pathways with significantly different attributions between *EGFR*-dependent (gene effect score ≤ -0.5; *n* = 123) and -independent cell lines (*n* = 709) (Mann-Whitney U test, FDR < 0.05; absolute Cliff’s delta ≥ 0.3; Supplementary Fig. S3B, upper panel). Functional annotation of these pathways revealed distinct biological programs associated with the two dependency states (Fig. 5B; Supplementary Fig. S3B, bottom panel). Prominent pathway features associated with stronger *EGFR* dependency included the *GAB1* signalosome, a mediator of *EGFR*-PI3K-AKT signaling, as well as cancer epigenetic aberration and tumor differentiation signatures. In contrast, weaker *EGFR* dependency was associated with integrin signaling, TGF-β signaling, and cancer drug-resistance signatures.

Notably, epithelial-mesenchymal transition (EMT)-associated signatures emerged among the most prominent features distinguishing *EGFR* dependency states. EMT-antagonizing signatures were associated with stronger *EGFR* dependency, whereas EMT-promoting signatures were associated with weaker dependency (Fig. 5B), implicating epithelial-mesenchymal cell state as a potential determinant of *EGFR* dependency. To further evaluate this model-derived association, we examined the expression of established EMT-associated markers. Consistent with the IG analysis, *EGFR*-dependent cell lines exhibited significantly higher expression of epithelial markers (*CDH1*, *OCLN*, *DSP*, and *TJP1*) and lower expression of mesenchymal markers (*CDH2*, *VIM*, and *MMP2*) and EMT-associated transcription factors (*SNAI1*, *ZEB1*, *ZEB2*, and *TWIST1*) than *EGFR*-independent cells (Fig. 5C). Together, these findings identify epithelial versus mesenchymal cell state as a prominent cross-lineage feature associated with *EGFR* dependency and independence.

### Pathway mechanisms underlying *MEN1* dependency in myeloid leukemia

We next applied our framework to identify therapeutically actionable dependencies and their associated pathway determinants in myeloid leukemia. Among the 2,458 genes evaluated, 439 (17.9%) showed significant enrichment of strongly dependent cell lines in myeloid leukemia (Fig. 1B). Cross-referencing these genes with 3,066 drug targets annotated in DrugBank^17^ identified 122 potentially druggable dependencies. We prioritized *MEN1*, which encodes the menin protein targeted by revumenib, for further investigation. *MEN1* dependency was highly enriched in hematological malignancies, with significant enrichment of strongly dependent CCLs in the myeloid and lymphoid lineages but not in solid tumor lineages (Fig. 6A). Menin interacts with the epigenetic regulator *KMT2A* to support leukemogenesis, establishing a therapeutic dependency in acute leukemias harboring *KMT2A* rearrangements (*KMT2A*r) or *NPM1* mutations (*NPM1*m)^18,19^. Consistent with the therapeutic relevance of this dependency, revumenib, which disrupts the menin-*KMT2A* interaction, was recently approved for relapsed or refractory acute leukemias with *KMT2A*r or *NPM1*m^20–22^.

**Figure 6.**
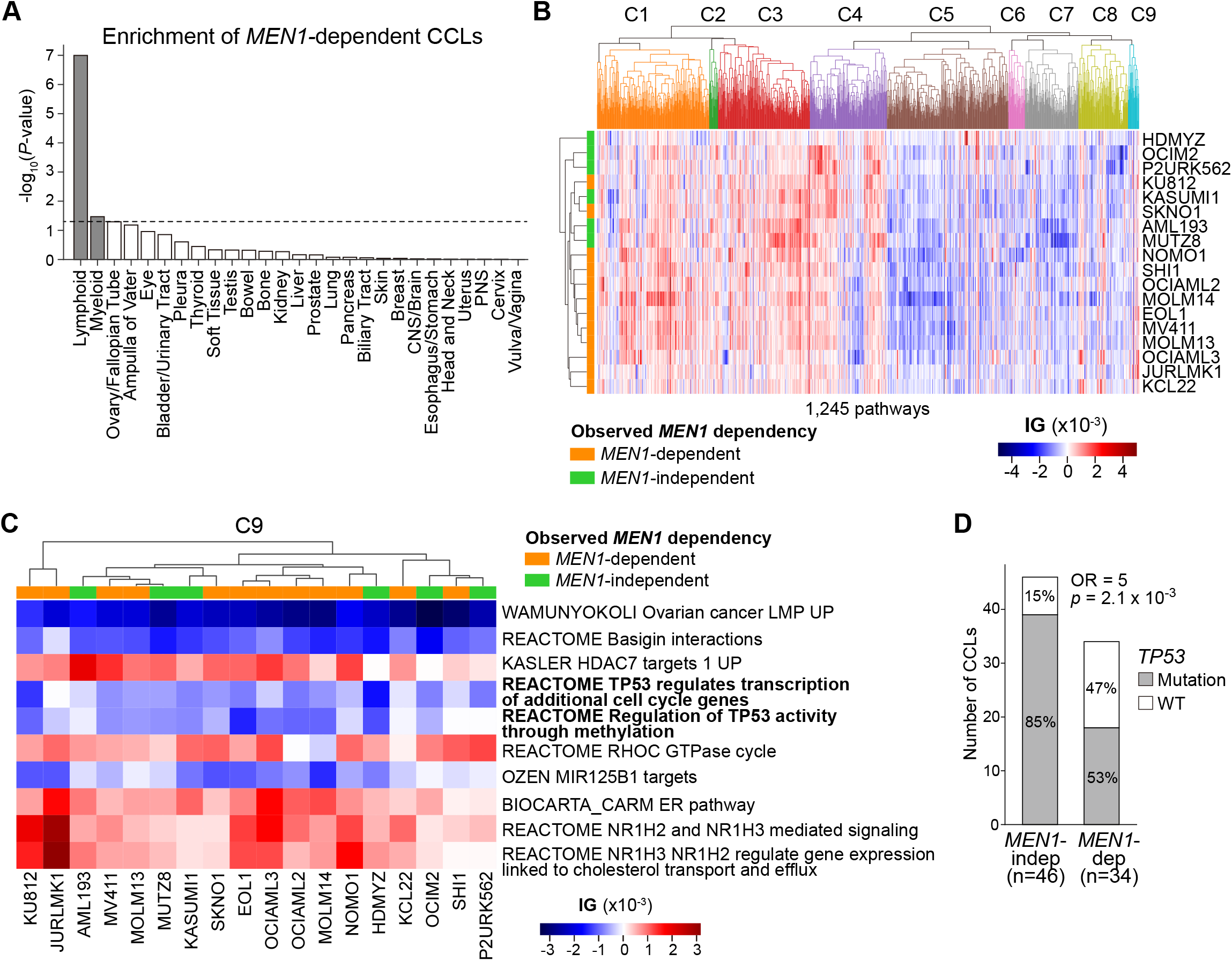
*MEN1* dependency in myeloid leukemia and its associated pathway networks. **(A)** Lineage enrichment of *MEN1*-dependent CCLs across cancer lineages. Statistical significance was determined using a one-tailed Fisher’s exact test (the dashed line indicates *P* = 0.05). **(B)** Heatmap showing the IG scores of the 1,245 pathways with substantial and consistent predictive contributions (absolute pathway IG ≥ median and SD ≤ median) across myeloid leukemia CCLs with concordant observed and predicted *MEN1* dependency status (*n* = 18). Pathways were grouped into nine distinct clusters (C1-C9) based on their IG profiles. CCLs are annotated by observed *MEN1* dependency status. **(C)** Heatmap showing the IG profiles of pathways in cluster 9 (C9) across myeloid leukemia CCLs. The two p53-related pathways are highlighted in bold. **(D)** Enrichment analysis of *TP53* mutational status (mutation vs. wild-type [WT]) in *MEN1*-independent (indep) relative to *MEN1*-dependent (dep) myeloid leukemia CCLs in the expanded DepMap 25Q3 dataset. Statistical significance was determined using a one-tailed Fisher’s exact test.

We next used model interpretation to investigate pathway features associated with *MEN1* dependency in myeloid leukemia cell lines with concordant observed and predicted dependency status (*n* = 18). PCA of pathway IG profiles showed modest separation between *MEN1*-dependent and -independent cells (Supplementary Fig. S4A), suggesting substantial overlap in their overall attribution profiles. We therefore prioritized pathways with both substantial predictive contributions (absolute pathway IG ≥ median) and consistent attribution across cells (SD of pathway IG ≤ median), identifying 1,245 pathways. Hierarchical clustering of their IG profiles across myeloid leukemia cell lines identified nine clusters with coordinated attribution patterns (C1-C9; Fig. 6B and Supplementary Fig. S4B). Among these, C5 and C9 showed the strongest contributions to *MEN1* dependency (Supplementary Fig. S4C). C9 included transcriptional and epigenetic programs, including p53-mediated cell-cycle regulation, methylation-associated p53 activation, HDAC7 transcriptional targets, CARM1 signaling, miR-125b targets, and basigin-mediated signaling (Fig. 6C). C5 was enriched for leukemic stemness and survival programs, including acute myeloid leukemia (AML) stem-cell signatures and IGF1 and TrkB signaling (Supplementary Fig. S4D).

Notably, p53 transcriptional activation pathways showed directional IG contributions associated with stronger *MEN1* dependency (Fig. 6C), suggesting a relationship between p53 functional state and *MEN1* dependency. We therefore examined *TP53* mutational status in *MEN1*-dependent and -independent myeloid leukemia cells (*n* = 80) in the expanded DepMap 25Q3 dataset. Consistent with the model-derived association, *TP53* mutations were significantly enriched in *MEN1*-independent cells (one-tailed Fisher’s exact test, odds ratio = 5.0, *P* = 2.1 × 10^-3^; Fig. 6D). These findings link p53 functional status to *MEN1* dependency and nominate *TP53* mutational status as a potential biomarker of this vulnerability in myeloid leukemia.

### Therapeutic translation of *MEN1* dependency in myeloid leukemia

To assess the therapeutic relevance of the model-derived *MEN1* dependency features, we examined their relationship with response to the menin inhibitor revumenib. In the PRISM drug-screening dataset^23^, revumenib response was indeed significantly correlated with *MEN1* dependency across myeloid leukemia cell lines (Pearson *r* = 0.50, *P* = 0.01; Fig. 7A), supporting an association between *MEN1* dependency features and pharmacological response to menin inhibition.

**Figure 7.**
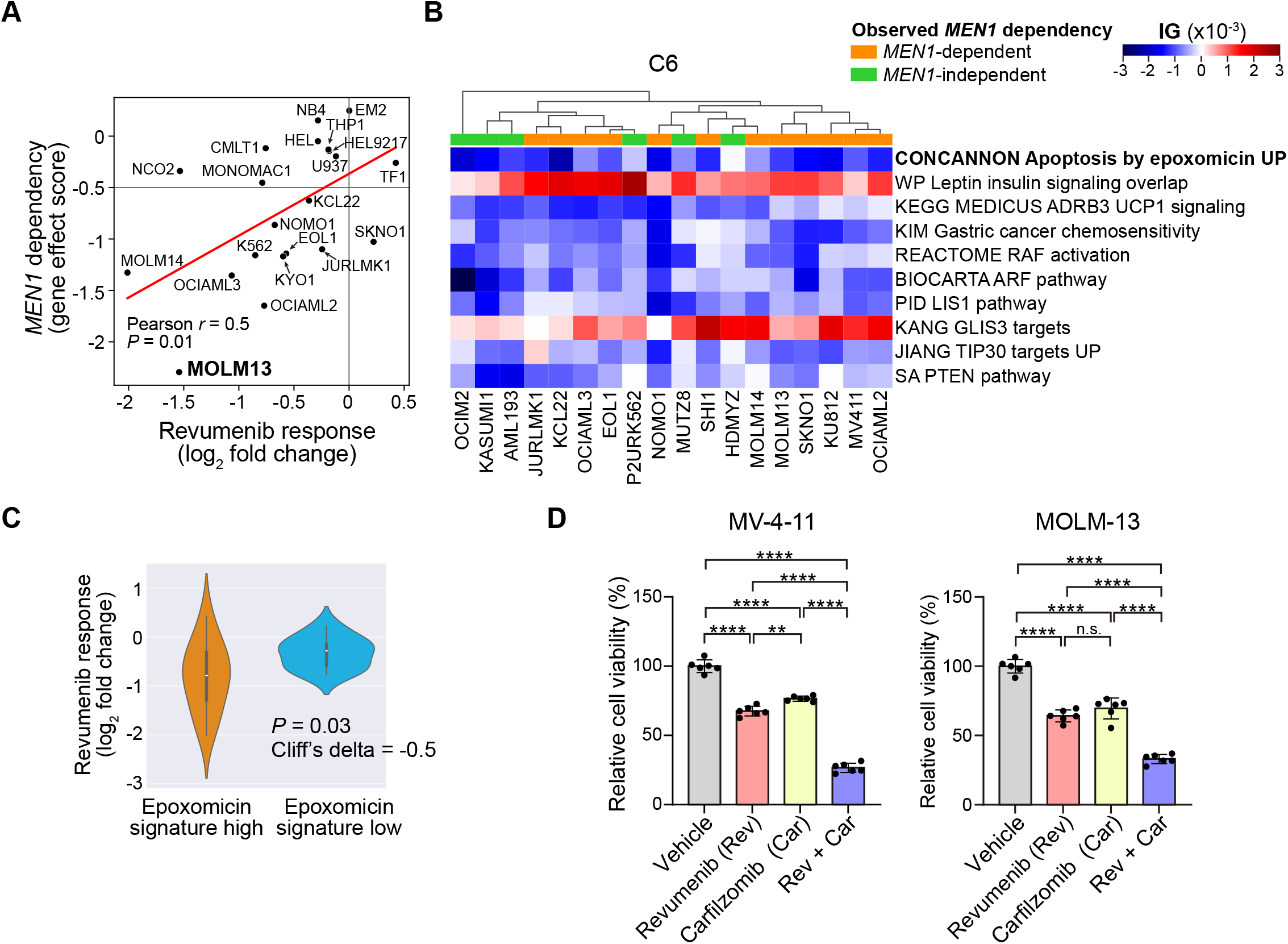
Pathway attributions of *MEN1* dependency reveal therapeutic strategies for revumenib treatment in myeloid leukemia. **(A)** Scatter plot showing the positive correlation between *MEN1* genetic dependency and pharmacological response to revumenib across myeloid leukemia CCLs (Pearson *r* = 0.5, one-tailed *P* = 0.01). Revumenib response data were obtained from the PRISM dataset and are represented as relative cell viability (log_2_ fold change). **(B)** Heatmap showing IG profiles of pathways in cluster 6 (C6) identified in Fig. 6B across myeloid leukemia CCLs, annotated by observed *MEN1* dependency status. CONCANNON Apoptosis by epoxomicin UP, discussed in the main text, is highlighted in bold. **(C)** Violin plots comparing revumenib response between myeloid leukemia CCLs with high and low activity scores (median cutoff) of the CONCANNON Apoptosis by epoxomicin UP signature. Statistical significance was determined using a one-tailed Mann-Whitney U test, with Cliff’s delta reported as the effect size. **(D)** MV-4-11 cells were treated with revumenib (Rev; 6.4 nM) or carfilzomib (Car; 1.44 nM), alone or in combination, for 48 hours. Cell viability was assessed using the CellTiter-Glo 2.0 Cell Viability Assay and normalized to the corresponding vehicle-treated controls. MOLM-13 cells were treated similarly with revumenib (800 nM) or carfilzomib (2.56 nM). Combination-treatment concentrations were selected based on the 48-hour single-agent dose-response curves. Data are from two independent experiments, each performed in triplicate. Vehicle, DMSO. Data are represented as mean ± SD. Statistical significance was determined using ordinary one-way ANOVA followed by Tukey’s multiple comparisons test. **, *P* < 0.01; ****, *P* < 0.0001; ns, not significant.

Building on this association, we examined whether pathway IG profiles could nominate potential combination strategies for revumenib. Notably, cluster C6 contained an epoxomicin-response signature (CONCANNON_APOPTOSIS_BY_EPOXOMICIN_UP), with higher activity associated with stronger *MEN1* dependency (Fig. 7B). Epoxomicin is a proteasome inhibitor, suggesting that proteasome inhibition could potentially enhance sensitivity to menin-targeted therapy. Consistent with this hypothesis, myeloid leukemia cell lines with higher activity of the epoxomicin-response signature showed greater sensitivity to revumenib in the PRISM dataset (Fig. 7C).

Guided by this model-derived association, we selected MV-4-11 and MOLM-13, two *KMT2A*r AML models with established menin dependency (Broad *MEN1* gene effect scores, -1.2 and -2.2, respectively), to experimentally test combined menin and proteasome inhibition. Carfilzomib, a clinically approved proteasome inhibitor related to epoxomicin, was selected to evaluate the effect of proteasome inhibition in combination with revumenib. Treatment with either revumenib or carfilzomib alone reduced cell viability, with fitted IC_50_ values of 8 nM and 1.4 nM, respectively, in MV-4-11 cells and 18 nM and 2 nM, respectively, in MOLM-13 cells (Supplementary Fig. S5). Importantly, combined revumenib and carfilzomib treatment significantly reduced cell viability compared with either single-agent treatment, producing an additional approximately 31-41 percentage-point reduction relative to revumenib alone in both cell lines (Fig. 7D). Together, these findings demonstrate how model-derived pathway attribution can generate experimentally testable therapeutic hypotheses and identify combined menin and proteasome inhibition as a potential therapeutic strategy in myeloid leukemia.

## Discussion

In this study, we addressed key limitations of existing predictive approaches by developing PathDep, an interpretable framework for predicting context-specific gene dependencies. Unlike previous approaches relying primarily on gene expression, PathDep uses pathway-level gene-set features to represent the functional state of cancer cells within a biologically informed feature space. We further introduced contrastive pretraining to efficiently leverage an independent CRISPR screening dataset, allowing dependency-informed functional relationships among KO genes learned from the Sanger screens to inform subsequent modeling of the Broad DepMap data. Both pathway-level features and contrastive pretraining improved predictive performance, and their integration enabled the final model to outperform established DeepDEP and elastic net approaches. Importantly, however, accurate prediction is not the endpoint of our framework, but rather the foundation for biological interpretation. By interrogating the trained model with IG, we can move beyond the “black box” of prediction to examine how cellular pathway states contribute to the predicted effect of a specific gene knockout and identify pathways associated with stronger or weaker dependency across cellular contexts. This prediction-to-interpretation strategy provides a systematic means to generate mechanistic and therapeutic hypotheses from large-scale dependency data. More broadly, our approach highlights the potential of computational NAMs to leverage large-scale human cancer data through interpretable data science for mechanistic discovery and therapeutic translation.

Our comparative analysis of baseline pathway activities, observed gene dependencies, and PathDep-derived IG profiles provides insight into how genetic vulnerabilities arise across cancer contexts. CCL-level IG profiles retained lineage-associated organization observed in baseline pathway activity profiles, whereas gene-lineage-level IG profiles revealed pronounced lineage-associated patterns of pathway attribution across distinct gene dependencies. This suggests that model interpretation captures distinct lineage-associated pathway contexts underlying gene dependency predictions, complementing information provided by baseline cellular states and observed dependency profiles. *EGFR* provided a clear example: lung, colorectal, and head and neck cancers exhibited largely distinct pathway contributions to *EGFR* dependency, indicating that reliance on the same oncogenic target can be associated with different biological programs across lineages. Conversely, comparison of *EGFR*-dependent and -independent cells across lineages identified a shared epithelial-mesenchymal axis, with epithelial programs associated with stronger *EGFR* dependency and EMT-associated programs with independence. The concordant expression of epithelial and mesenchymal markers further supported this model-derived association, illustrating how interpretation can reveal both lineage-specific mechanisms and broader biological states associated with a common vulnerability. These findings illustrate how model interpretation can connect shared genetic vulnerabilities to their underlying cellular contexts, moving beyond dependency prediction to generate mechanistic hypotheses about cancer-specific vulnerabilities.

Myeloid leukemia sensitivity to *MEN1* loss provides a therapeutic rationale for menin inhibition. Menin maintains leukemogenic transcriptional programs, including *HOXA* and *MEIS1* expression, in AML harboring *KMT2A*r or *NPM1*m. Revumenib, a first-in-class oral menin inhibitor, received FDA approval for relapsed or refractory (R/R) acute leukemia with *KMT2A*r in 2024^21^ and subsequently for *NPM1*m R/R AMLs in 2025^22^. By disrupting the menin-*KMT2A* interaction, revumenib represses the expression of core leukemogenic drivers (*HOXA9*, *MEIS1*, *PBX3*, and *CDK6*) while concurrently enhancing the expression of differentiation-associated genes (*CD11b* and *CD14*)^20^. Although genetic dependency does not necessarily translate directly to pharmacological sensitivity, given the differences between gene loss and target inhibition, the observed concordance between *MEN1* dependency and revumenib response supports the translational relevance of this model-derived vulnerability. However, a subset of patients fails to achieve complete remission^20,21^ or develops acquired resistance driven by somatic *MEN1* mutations^24^. Beyond *MEN1* mutations, our model interpretation identified p53 pathway activation as a prominent feature associated with *MEN1* dependency, suggesting that *TP53* mutation status may serve as a candidate biomarker of response to menin inhibitors. Consistent with this finding, recent *in vitro* studies have linked loss of *TP53* function to revumenib resistance^25^, further supporting a functional relationship between p53 signaling and menin dependency.

Combination strategies may provide an additional means to enhance menin-targeted therapy and overcome resistance. Menin inhibitors have shown preclinical synergy with the *BCL2* inhibitor venetoclax^26^, and several clinical trials are evaluating revumenib in combination with established AML regimens^18,27^. Recent clinical activity of revumenib-based combinations with decitabine/cedazuridine and venetoclax, or azacitidine and venetoclax, in AML harboring *KMT2A*r or *NPM1*m further supports the therapeutic potential of combination strategies for menin inhibition^28,29^. Our model identified an epoxomicin-induced apoptosis signature associated with stronger *MEN1* dependency, suggesting proteasome inhibition as an additional combination strategy. Consistent with this model-derived hypothesis, combined revumenib and carfilzomib significantly reduced *KMT2Ar* AML cell viability compared with either agent alone. Proteasome inhibition has also shown antileukemic activity in previous preclinical and clinical studies^30,31^, providing independent support for targeting this pathway in AML. Further investigation of the biological relationship between proteasome activity and menin dependency, as well as validation across additional AML models, will be important for determining the translational potential of this combination.

Several limitations also suggest opportunities for future development. First, our analysis focused primarily on cancer cell lines, leveraging the Broad and Sanger datasets as the largest systematic CRISPR dependency resources used in this study. This setting was well suited to our primary goal of identifying molecular pathways associated with genetic dependencies, but direct translation to patient tumors remains to be established. Machine learning strategies such as transfer learning and domain adaptation, as explored by existing models, may provide a route for extending cell line-derived dependency mechanisms to patient molecular profiles^9,10^. Emerging large-scale CRISPR screens in patient-derived organoids^2,4^ could further provide more physiologically relevant systems for model training and validation as these datasets become broadly available. Second, we used a relatively simple dual-branch CNN architecture, informed by our recent study of pan-cancer gene expression data^32^, to accommodate the approximately 1,000 cell lines available for training relative to the high dimensionality of genomic data. Consistent with our previous studies^33,34^, pathway-level gene-set representation reduced the dimensionality of gene-level inputs while capturing biologically organized functional information, whereas contrastive pretraining further improved data efficiency by leveraging independent dependency information. Larger and more diverse dependency datasets may enable evaluation of more flexible model architectures. At the same time, pathway-based modeling is constrained by the coverage and quality of existing gene-set annotations. Future integration of expanded gene-set resources and knowledge graphs, potentially enabled by large language model-assisted literature curation^35,36^, may provide richer representations of biological relationships and further improve model interpretation. Finally, although IG identifies pathway features that contribute to model predictions and can generate mechanistic hypotheses, these attributions do not by themselves establish causal relationships. Systematic genetic and pharmacological perturbation will therefore be important for validating model-derived mechanisms, as illustrated by our experimental evaluation of the revumenib-carfilzomib combination.

## Materials and methods

### Gene dependency data

The primary gene dependency dataset used in this study was obtained from genome-wide CRISPR-Cas9 loss-of-function screens conducted by the Broad Institute, covering the knockout of 18,443 genes across 1,100 CCLs from the DepMap public data portal (23Q4 version; https://depmap.org/portal/)^1,2^. Of the initial 1,100 CCLs, 1,021 with available gene expression data were retained for predictive model development. The Broad gene dependency data were preprocessed by retaining genes with less than 10% missing values across 1,021 CCLs, followed by further selection of genes exhibiting variable dependency profiles (SD of gene effect scores ≥ 0.2), yielding 2,465 genes. The remaining missing values in the resulting dataset (1,021 CCLs × 2,465 genes) were imputed using the *KNNImputer* function of the Python *scikit-learn* library (default of *n_neighbors* = 5; RRID:SCR_002577). Chronos gene effect scores quantify the loss-of-fitness effect associated with gene knockout, with more negative values indicating stronger dependency^37^. A gene effect score ≤ -0.5 was used to define strong dependency in this study, consistent with the DepMap documentation. The Sanger Institute Project Score dataset, also obtained through the DepMap portal, comprises genome-wide CRISPR screens of 17,458 genes across 318 CCLs^3,4^. We selected 69 Sanger-specific CCLs that did not overlap with the 1,021 CCLs included in the Broad dataset and retained 3,369 genes with variable dependency profiles across these CCLs (SD of Chronos gene effect scores ≥ 0.15).

For independent validation, we utilized two additional datasets. The first comprised 93 CCLs newly profiled in the Broad CRISPR dataset (25Q3 version). The second was an integrated RNAi dependency dataset^12^ combining three large-scale screens, including Broad Institute Project Achilles, Novartis Project DRIVE, and the Marcotte *et al.* breast cell line dataset. Gene dependencies from these screens were estimated and integrated using the DEMETER2 model. The resulting RNAi dataset was obtained from the Broad DepMap portal and contained gene dependency profiles for 17,309 genes across 712 CCLs.

### Gene expression and pathway activity data of CCLs

We obtained gene expression data of CCLs from the DepMap portal. Expression levels of protein-coding genes from RNA-seq data were quantified as log_2_(TPM + 1), where TPM denotes transcripts per million. Gene expression data from the 23Q4 (1,479 CCLs × 19,193 genes) and 25Q3 (1,699 CCLs × 19,215 genes) DepMap versions were used for model training/testing and independent validation, respectively. To generate pathway activity profiles of the 1,021 cell lines, we performed single-sample Gene Set Enrichment Analysis (ssGSEA) using the Python GSEApy package^38^ (RRID:SCR_025803) to transform the gene expression profile of each CCL into normalized enrichment scores representing pathway and functional gene-set activities. Genes were ranked by their expression levels (*sample_norm_method* = *’rank’*), and enrichment was evaluated against 7,233 curated gene sets from the Molecular Signatures Database (MSigDB, 2023.2.Hs version), including genetic and chemical perturbation (CGP) gene sets and canonical pathways (CPs) derived from Reactome, KEGG (RRID:SCR_012773), PID, BioCarta (RRID:SCR_006917), and WikiPathways (RRID:SCR_002134) pathway databases^39^. Gene sets containing 15-500 genes were retained (*min_size* = 15 and *max_size* = 500), yielding a pathway activity matrix of 1,021 cell lines by 5,136 gene sets.

### Functional fingerprint data of KO genes

To construct the pathway-based functional fingerprints of each KO gene, we used the 5,136 CGP and CP gene sets used to generate the CCL pathway activity matrix. Each KO gene was represented by a binary functional fingerprint vector indicating its membership in each of the 5,136 gene sets (1 = involved; 0 = not involved). We constructed an initial functional fingerprint matrix comprising 2,465 KO genes included in the processed gene dependency data and 5,136 gene sets. To remove sparse features, we excluded gene sets containing fewer than 0.1% of the 2,465 KO genes. Subsequently, KO genes with no membership in any of the retained gene sets were excluded. This filtering process yielded a final functional fingerprint matrix comprising 2,458 KO genes and 4,017 gene sets.

### Input data for developing a gene dependency predictive model

To train and evaluate our predictive framework, we constructed a unified input dataset by integrating the pathway activity profiles of CCLs (1,021 CCLs × 5,136 gene sets), the functional fingerprints of KO genes (2,458 KO genes × 4,017 gene sets), and their corresponding gene dependency data (1,021 CCLs × 2,465 KO genes). To ensure feature consistency across the two input modalities, we aligned the pathway activity profiles of CCLs and the functional fingerprints of KO genes by mapping both onto a shared feature space comprising the same 4,017 gene sets included in the functional fingerprints. Finally, we employed the resulting dataset of 1,021 CCLs and 2,458 KO genes to develop the gene dependency predictive model, with the 4,017 gene sets serving as input features.

### Design and performance evaluation of the gene dependency predictive model

Our CNN model was developed to predict the dependency of a target gene KO in a given CCL using the CCL pathway activity profile and KO-gene functional fingerprint as paired inputs (Fig. 2A). To generate the CNN inputs, the one-dimensional (1D) vectors representing cellular pathway activities and KO-gene functional fingerprints were zero-padded and reshaped into 64 × 64 two-dimensional (2D) matrices. A dual-branch CNN architecture was designed to extract latent representations from the two input modalities. The outputs from the two CNN branches were concatenated and passed through a fully connected neural network to generate a predicted gene effect score. The predictive model was trained and tested on the Broad gene dependency data of 1,021 CCLs and 2,458 KO genes (2,509,618 samples). The CCLs were randomly partitioned into a training set (80%) for model fitting, a validation set (10%) for monitoring training performance and mitigating overfitting, and a testing set (10%) for evaluating the predictive performance. This partitioning and evaluation process was repeated 30 times using random partitions to assess the robustness of model performance. To evaluate model performance on the testing set, we computed the Pearson correlation coefficient (*r*) between predicted and observed gene effect scores for each KO gene across CCLs (per-gene *r*) and for each CCL across KO genes (per-cell *r*).

The predictive model was implemented in Python using the Keras 3 API with a TensorFlow 2.16 backend. Each CNN branch was designed to process a 64 × 64 single-channel input matrix.

Each branch consisted of a 2D convolutional layer with a rectified linear unit (ReLU) activation function. Subsequently, a max-pooling layer was applied to reduce the spatial dimensions. Finally, a flattening layer was utilized to transform the pooled 2D feature maps into a 1D latent feature vector. During model training, optimization was performed using the Adam algorithm to minimize the mean squared error (MSE) between predicted and observed gene effect scores. A linear activation function was assigned to the output layer to fit the unbounded continuous distribution of the gene effect scores. To optimize the model configuration, we performed hyperparameter optimization using the *RandomSearch* tuner provided by the *KerasTuner* library. The tuner evaluated randomly sampled combinations of hyperparameters within a predefined search space, including the number of filters and kernel size of the 2D convolutional layer, the pool size of the max-pooling layer, the number of layers and units within the fully connected dense network, and the learning rate.

### Contrastive learning using Sanger CRISPR data

To capture the functional similarities between genes through contrastive learning, we implemented a Siamese neural network consisting of two identical subnetworks that share a common set of weights. Each subnetwork processes its respective input to generate a lower-dimensional embedding vector. During supervised contrastive learning, the network is optimized to minimize the distance between embeddings of functionally similar genes while maximizing the distance between those of dissimilar functions. This optimization procedure enables the resulting embedding space to encode gene functional relationships learned from the training data.

The contrastive learning framework was trained using the Sanger CRISPR screening data to optimize the gene functional embeddings using the Adam optimizer and a contrastive loss function (Fig. 2B). Specifically, the framework utilized CNN-based subnetworks to process the functional fingerprints of genes as inputs. These subnetworks employed 2D convolutional layers with ReLU activation, followed by max-pooling layers. The resulting pooled 2D feature maps were transformed into 1D feature vectors via a flattening layer and subsequently processed by a fully connected dense layer with a hyperbolic tangent (Tanh) activation function, ultimately producing a 128-dimensional embedding vector.

To generate training labels, the functional similarity of gene pairs was determined based on the Pearson correlation coefficient between their gene dependency profiles across CCLs. Gene pairs with Pearson correlation coefficients ≥ 0.7 and ≤ 0.3 were classified as similar and dissimilar, respectively. Dissimilar gene pairs were down-sampled to match the number of similar gene pairs. The resulting balanced dataset of 50,416 labeled gene pairs was randomly partitioned into training (90%) and validation (10%) sets.

Within the latent space, the distance between gene embeddings was quantified using Euclidean distance, which was subsequently mapped to a classification probability using a sigmoid activation function at the output layer. The performance of this binary classification task was evaluated using classification accuracy. We used the *RandomSearch* tuner to optimize the hyperparameters, comprising the number of filters and kernel size of the 2D convolutional layer, the pool size of the max-pooling layer, the number of units in the fully connected dense layer, and the learning rate.

### Model interpretability using Integrated Gradients (IG)

To quantify the contribution of each pathway-level feature to predicted gene dependencies, we employed the IG method^13^, a feature attribution technique that satisfies the axioms of sensitivity and implementation invariance. The IG score for each input feature is calculated by integrating the gradients of the model’s prediction function along a linear path from a baseline to the actual input. We applied a sign adjustment to the conventional IG formulation. Mathematically, the sign-adjusted IG score for a given feature is defined as follows:

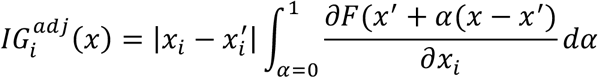

where *x_i_* denotes the *i*-th pathway-level feature, and *x*^′^ is the baseline input, defined as the mean pathway activity across all cell lines. The sign adjustment preserves the absolute magnitude of conventional IG attributions while reorienting their signs to ensure consistent directional interpretation of pathway effects regardless of whether the observed pathway activity is above or below its baseline. Specifically, positive sign-adjusted IG scores indicate that increasing pathway activity is associated with higher predicted gene effect scores (weaker dependency), whereas negative scores indicate that increasing pathway activity is associated with lower predicted gene effect scores (stronger dependency). The absolute value of each sign-adjusted IG score represents the magnitude of the pathway feature’s directional attribution. These scores were used to rank and identify key biological pathways associated with the predicted dependency of each specific gene across CCLs. To calculate the sign-adjusted IG scores, we generated a series of *m* discrete steps (where *m* = 50 in our implementation) between the baseline *x*^′^ and the original input *x*. This defined a path of interpolated inputs 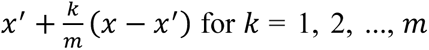. For each interpolated input along the path, we computed the gradients of the model’s output (predicted gene effect score) with respect to the input features using backpropagation. The gradients collected across all interpolation steps were integrated numerically using the trapezoidal rule. The IG algorithm, including the sign adjustment, was implemented in Python, adapted from the official Keras tutorial (https://keras.io/examples/vision/integrated_gradients). To focus biological interpretation on predictions consistent with observed dependency status, all downstream IG analyses were restricted to cell line-KO gene pairs with concordant observed and predicted dependency status (both gene effect scores ≤ -0.5 or both > -0.5).

### Differential IG analysis

We performed differential IG analysis to identify pathways associated with the predicted gene dependency of a specific gene in a target cancer lineage. Both the target lineage and background CCLs were restricted to cell lines with concordant observed and predicted dependency status for the gene of interest. We first retained pathways with non-negligible contributions to model predictions in at least one of the two groups (target lineage or background CCLs), defined by IG distributions significantly different from zero (one-sample Wilcoxon signed-rank test, FDR < 0.05; absolute rank-biserial correlation ≥ 0.1). Among these pathways, we identified those with significantly different IG distributions between the target lineage and background CCLs (Mann-Whitney U test, FDR < 0.05; absolute Cliff’s delta ≥ 0.3) as differential pathways associated with the predicted gene dependency in the target lineage. Lineage-specific pathway attributions were further selected from these differential pathways as those whose IG values did not differ significantly from zero in background CCLs (Wilcoxon signed-rank test), suggesting that their contributions to model predictions were primarily restricted to the target lineage.

### Cell lines

MV-4-11 cells (RRID:CVCL_0064; male) were obtained from the American Type Culture Collection (ATCC) and cultured in Iscove’s Modified Dulbecco’s Medium (IMDM; Gibco) supplemented with 10% fetal bovine serum (FBS; HyClone) and 1× penicillin-streptomycin (Pen-Strep; Gibco). MOLM-13 cells (RRID:CVCL_2119; male) were obtained from AddexBio and cultured in RPMI 1640 medium (Gibco) supplemented with 10% FBS and 1× Pen-Strep. Cells were maintained at 37°C in a humidified incubator with 5% CO_2_. Cell lines obtained from the indicated sources were expanded and cryopreserved in aliquots at early passages. For experiments, cells were used within 15 passages after thawing. Cell lines were authenticated by short tandem repeat (STR) profiling (Labcorp; latest testing date: October 2026) and tested for *Mycoplasma* contamination using the MycoAlert Mycoplasma Detection Kit (Lonza; latest testing date: September 2026).

### Cell viability assay

MV-4-11 and MOLM-13 cells were seeded in 96-well plates in complete medium (1 × 10^4^ cells/well). For single-agent assays, cells were treated with revumenib (MCE; HY-136175) or carfilzomib (MCE; HY-10455) at the indicated concentrations for 48 hours. For combination assays, cells were treated with the indicated concentrations of revumenib and carfilzomib, either alone or in combination, for 48 hours. For MOLM-13 combination studies, 800 nM revumenib was selected from the plateau region of the 48-hour dose-response curve. Cell viability was measured using the CellTiter-Glo 2.0 Cell Viability Assay (Promega) according to the manufacturer’s instructions. Luminescence values were normalized to the vehicle-treated controls (dimethyl sulfoxide; DMSO). IC_50_ values were estimated by fitting dose-response curves using a four-parameter logistic (4PL) nonlinear regression model. When unconstrained fitting was unstable, a constrained 4PL model (Top ≤ 120%, Bottom ≥ 0%) was used.

## Acknowledgments

This work was supported by the National Institutes of Health (R00CA248944, R03CA305794, and R01LM015188 to Y.-C.C.; and P30CA047904 to the UPMC Hillman Cancer Center and Y.-C.C.), Indiana University Simon Comprehensive Cancer Center (IUSCCC) Early Career Investigator Award to T.-C.H., the Wells Center Translational/Emerging Therapies Award to T.-C.H., the American Society of Hematology (ASH) Scholar Award to T.-C.H., the Leukemia Research Foundation (LRF) New Investigator Research Grant to T.-C.H. and Y.-C.C. This work was also supported by the Advancing Scientific Programs of Independently-funded Researchers (ASPIRE) program in the Department of Medicine at the University of Pittsburgh to Y.-C.C. The funding sources had no role in the design of the study and collection, analysis, and interpretation of data and in writing the manuscript. We also thank the Center for Research Computing and Data (RRID:SCR_022735) at the University of Pittsburgh, supported in part by the National Institutes of Health (S10OD028483), for providing the computational resources that supported the analyses presented in this study.

## Author contributions

Conceptualization, C.-H.S. and Y.-C.C.; Methodology, C.-H.S., Y.T., T.-C.H., and Y.-C.C.; Validation, T.-C.H.; Formal Analysis, C.-H.S.; Investigation, C.-H.S., T.-C.H., and Y.-C.C.; Data Curation, C.-H.S.; Writing – Original Draft, C.-H.S.; Writing – Review & Editing, K.Q., S.I., R.K., W.D., T.-C.H., and Y.-C.C.; Supervision, Y.-C.C.; Funding Acquisition, T.-C.H. and Y.-C.C. All authors reviewed and approved the final manuscript.

## Statement of Significance

PathDep integrates pathway-informed deep learning and model interpretation to uncover context-specific cancer dependencies, identify associated biological programs, and guide experimentally testable therapeutic strategies, linking computational prediction with translational cancer research.

