## Supplementary Figures S1-S5 for "Interpretable pathway-informed deep learning decodes context-specific cancer dependencies"

### Supplementary Figures

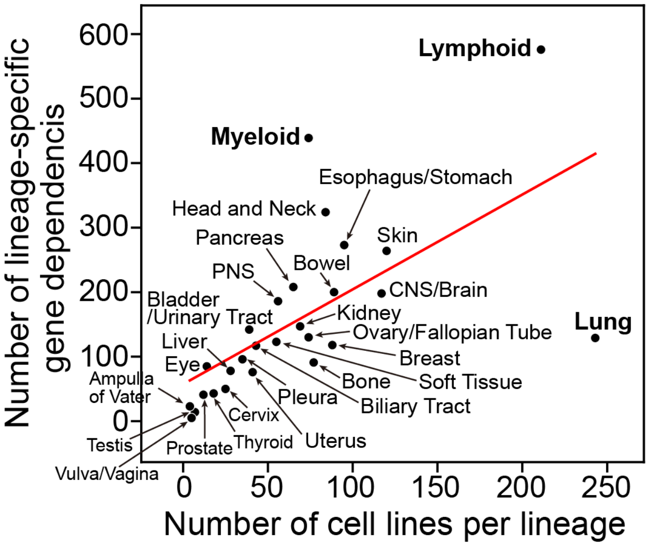



**Supplementary Figure S1. Association between cancer lineage sample size and the number of lineage-specific gene dependencies.** Scatter plot showing the relationship between the number of cancer cell lines and the number of lineage-specific gene dependencies across 27 cancer lineages. Each data point represents a cancer lineage, and the red line indicates the linear regression fit.

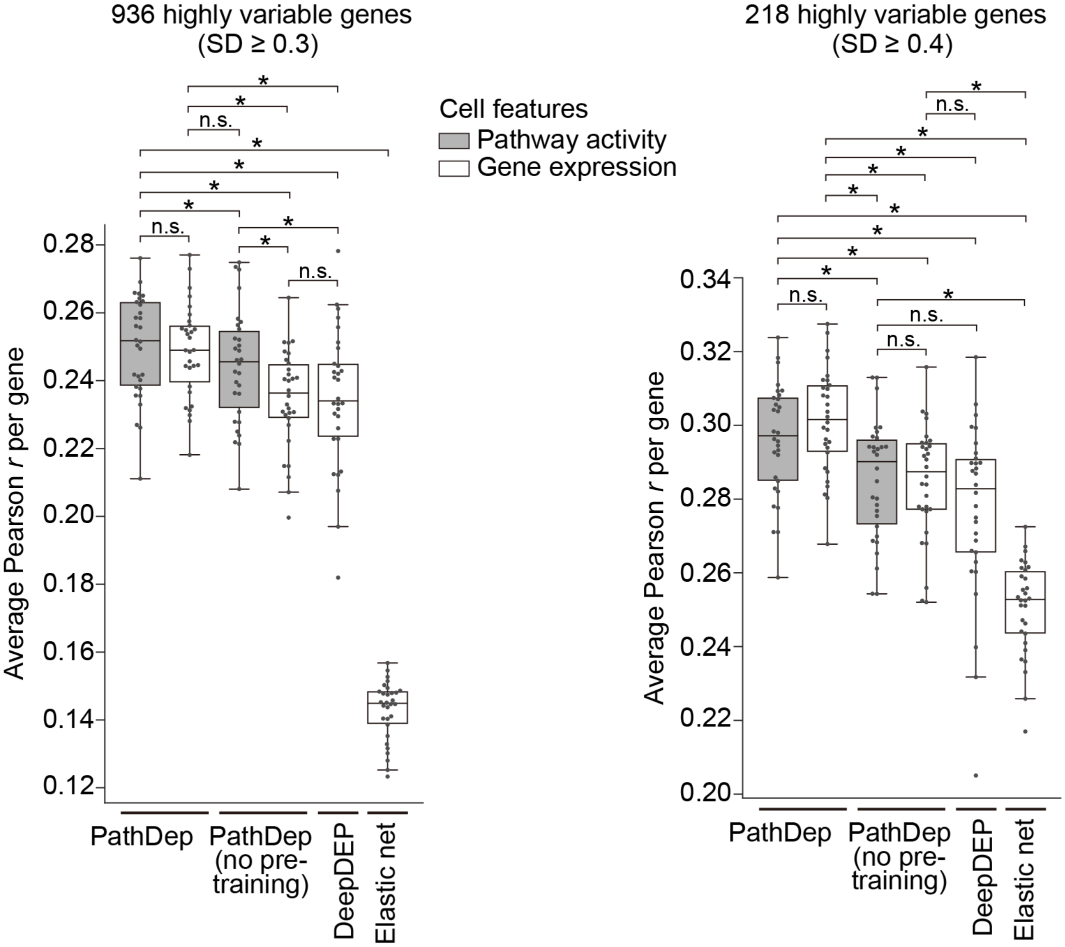


**Supplementary Figure S2. Performance comparison of PathDep and other gene dependency prediction models for highly variable genes.** As in Fig. 3B in the main text, models were trained using either pathway features (gray boxes) or gene expression profiles (white boxes) as cell features. Highly variable genes were defined using gene effect score SD thresholds of $\geq 0.3$ (left; 936 genes) and $\geq 0.4$ (right; 218 genes). Predictive performance was evaluated as the average Pearson correlation coefficient ($r$) per gene across 102 held-out CCLs. Box plots show the distribution of average correlations across 30 independent random data partitions. Statistical significance between models was determined using a paired one-tailed Student’s t test (*, $P < 0.05$; ns, not significant).

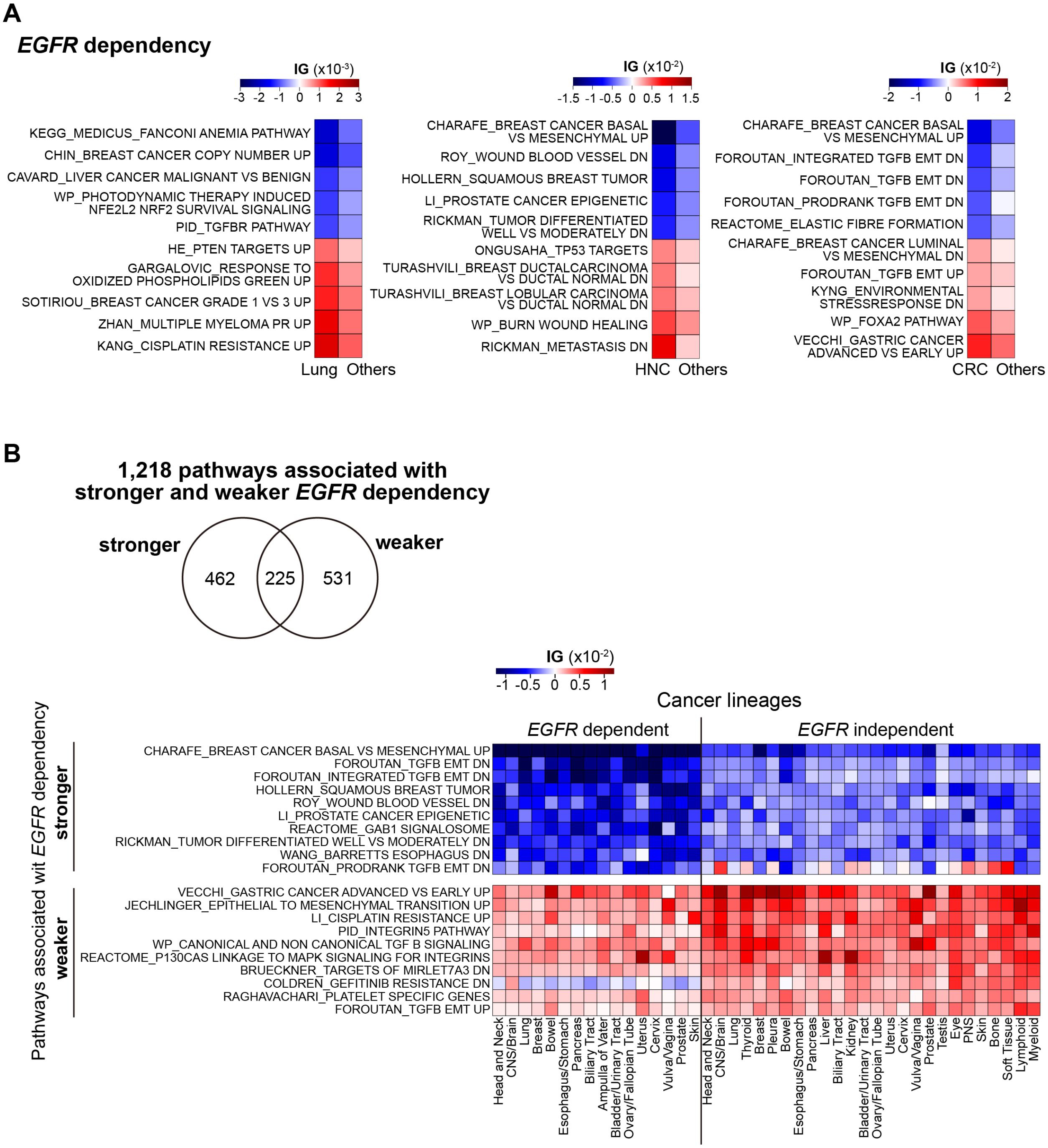



**Supplementary Figure S3. Pathway IG profiles associated with *EGFR* dependency across cancer lineages.** All IG analyses were restricted to CCLs with concordant observed and predicted *EGFR* dependency status. **(A)** Heatmaps showing differential pathway IG profiles associated with *EGFR* dependency in lung, head and neck (HNC), and colorectal (CRC) cancers compared with all other cancer lineages. Selected pathways with stronger (negative IG; blue) or weaker (positive IG; red) *EGFR* dependency are shown. **(B)** Differential IG analysis comparing *EGFR*-dependent (gene effect score $\leq$ -0.5; $n = 123$) and *EGFR*-independent ($n = 709$) CCLs across cancer lineages. The Venn diagram (top) summarizes 1,218 differential pathways associated with stronger or weaker *EGFR* dependency, including 225 pathways shared between the two groups. The heatmap (bottom) shows IG profiles of representative pathways associated with stronger (negative IG; blue) or weaker (positive IG; red) *EGFR* dependency across cancer lineages, with CCLs grouped by observed *EGFR* dependency status. Differential pathways were identified using a Mann-Whitney U test (FDR $< 0.05$; absolute Cliff’s delta $\geq 0.3$).

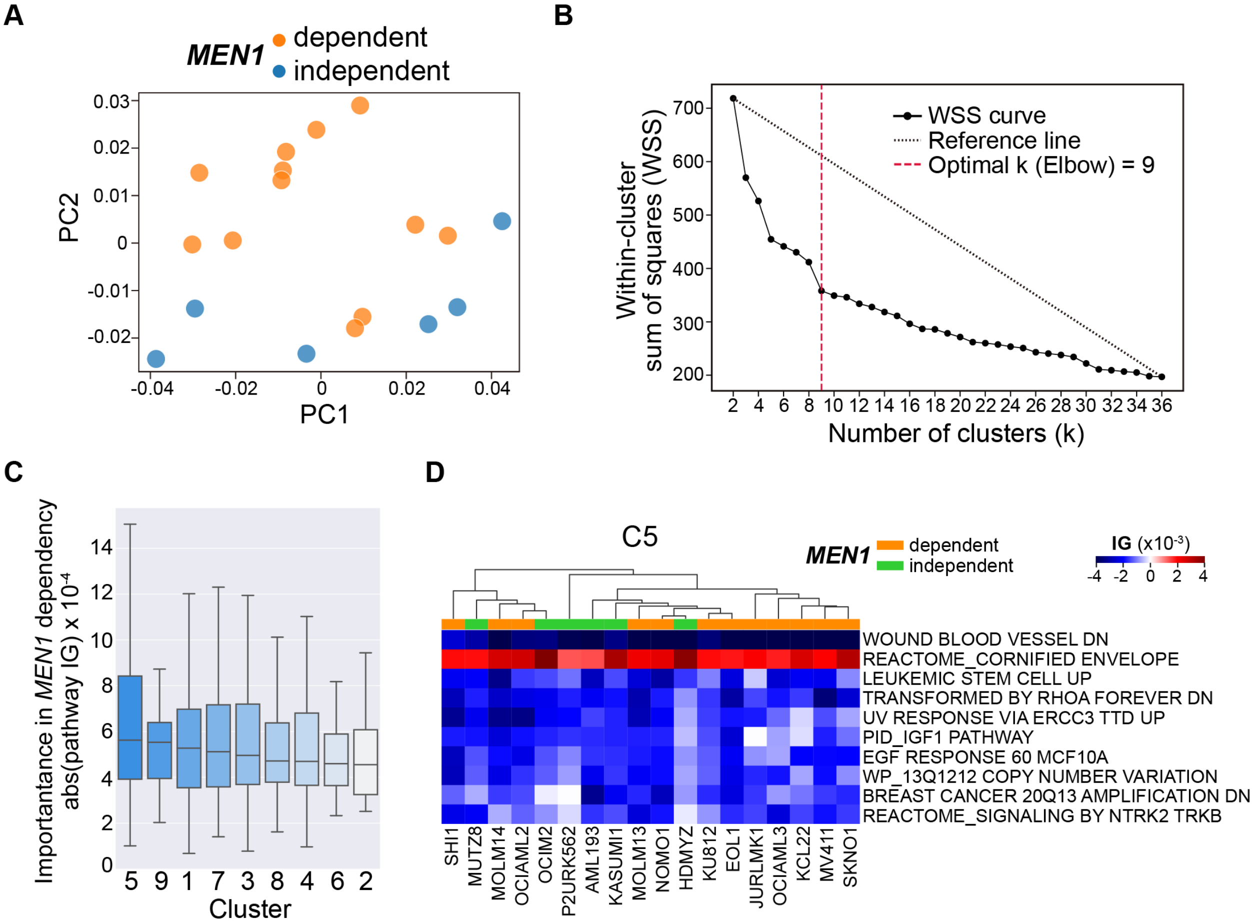



**Supplementary Figure S4. Pathway attribution patterns associated with *MEN1* dependency in myeloid leukemia.** All IG analyses were restricted to myeloid leukemia CCLs with concordant observed and predicted *MEN1* dependency status ($n = 18$). **(A)** Principal component analysis (PCA) of pathway IG profiles across *MEN1*-dependent and *MEN1*-independent myeloid leukemia CCLs. **(B)** Elbow analysis of within-cluster sum of squares (WSS) used to determine the number of clusters for hierarchical clustering of the 1,245 prioritized pathways, identifying nine clusters (C1-C9). **(C)** Distribution of pathway importance across the nine clusters, quantified as the median absolute IG value for *MEN1* dependency. **(D)** Heatmap showing IG profiles of pathways in cluster 5 (C5) across myeloid leukemia CCLs, with CCLs annotated by observed *MEN1* dependency status.

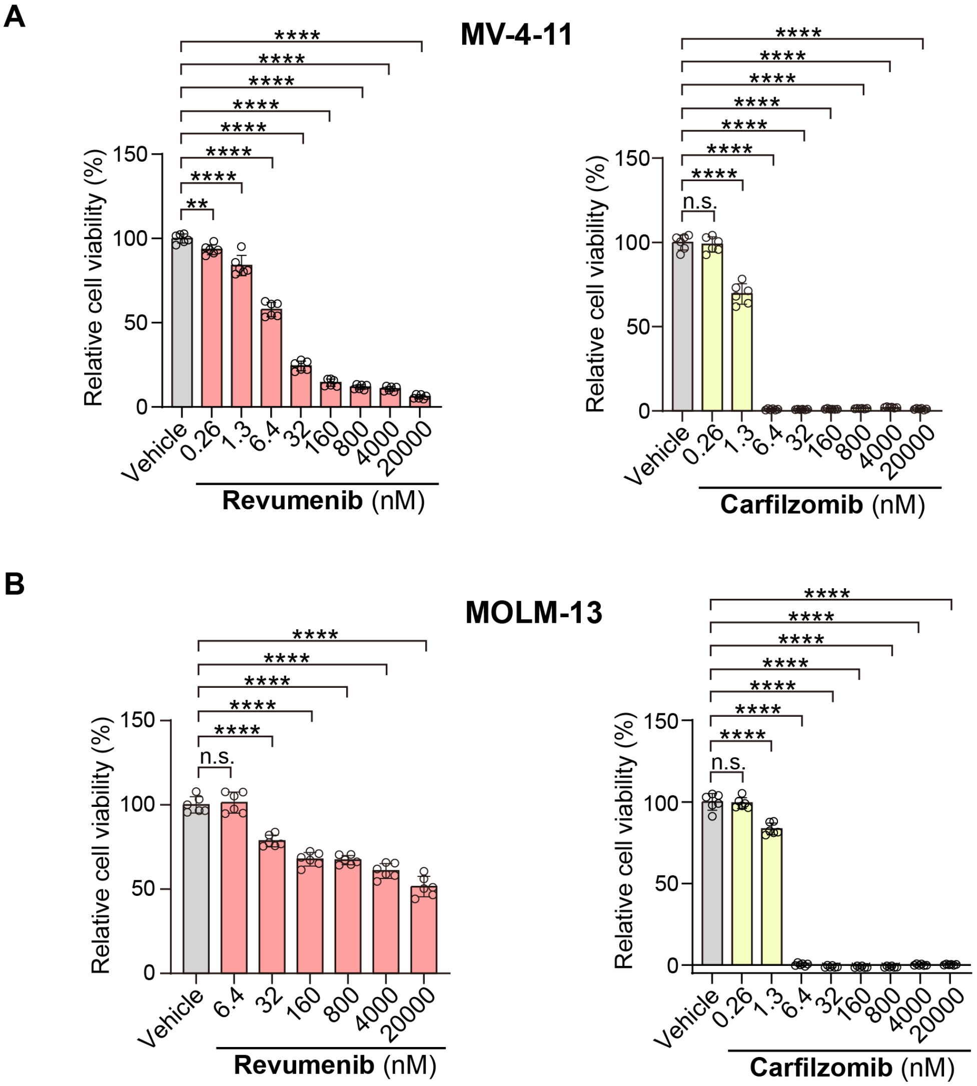


**Supplementary Figure S5. Single-agent effects of revumenib and carfilzomib on AML cell viability. (A)** MV-4-11 cells were treated with revumenib (0.256-20,000 nM) or carfilzomib (0.256-20,000 nM) for 48 hours. Cell viability was assessed using the CellTiter-Glo 2.0 Cell Viability Assay and normalized to the corresponding vehicle-treated controls. Data are from two independent experiments, each performed in triplicate. $IC_{50}$ values were calculated by nonlinear regression (revumenib: $IC_{50} = 7.951$ nM; carfilzomib: $IC_{50} = 1.432$ nM). **(B)** MOLM-13 cells were treated with revumenib (6.4-20,000 nM) or carfilzomib (0.256-20,000 nM) for 48 hours. Cell viability was assessed and normalized as described for panel A. Data are from two independent experiments, each performed in triplicate. $IC_{50}$ values were calculated by nonlinear regression (revumenib: $IC_{50} = 17.94$ nM; carfilzomib: $IC_{50} = 1.961$ nM). For both panels, vehicle was DMSO. Data are presented as mean ± SD. Statistical significance was determined using ordinary one-way ANOVA followed by Dunnett’s multiple comparisons test. **, $P \leq 0.01$; ****, $P \leq 0.0001$; ns, not significant.
